# Isolation and characterization of wastewater derived bacteriophage against *Neisseria* spp.

**DOI:** 10.64898/2026.12.02.770517

**Authors:** Saïd Abdellati, Anurag Kumar Bari, El Miri Nardjis, Irith De Baetselier, Thibaut Vanbaelen, Bavo Verhaegen, Koenraad Van Hoorde, Frederic Brassinne, Jean Paul Pirnay, John Rossen, Jan Mast, Basil Britto Xavier, Maia Merabishvili, Chris Kenyon, Sheeba Santhini Manoharan-Basil

**Affiliations:** Department of Clinical Sciences, Institute of Tropical Medicine Antwerp, 2000 Antwerp, Belgium; Department of Medical Microbiology and Infection Prevention, Antimicrobial Resistance, Genomics and Epidemiology (AGE) Research Group, University Medical Center Groningen, University of Groningen, Groningen, The Netherlands; Foodborne pathogens, Infectious diseases in humans, Sciensano, 1050 Brussels, Belgium; Service trace Elements and Nanomaterials, Sciensano, 1180 Brussels, Belgium; LabMCT, Queen Astrid Military Hospital, 1120 Brussels, Belgium; Department of Pathology, University of Utah School of Medicine, Salt Lake City, United States of America; Department of Medicine, University of Cape Town, Cape Town 7700, South Africa

**Keywords:** **Keywords**: bacteriophage, *Neisseria gonorrhoeae*, commensal *Neisseria*, *Neisseria subflava*

## Abstract

**Background:** Antimicrobial-resistant *Neisseria gonorrhoeae* is a major public health concern, requiring alternative therapies. Although prophage-associated sequences occur in gonococcal genomes, no naturally occurring bacteriophage capable of productive lytic infection has been conclusively characterized. We investigated wastewater-derived bacteriophages active against *Neisseria* species.

**Methods:** Seventy-nine wastewater samples from 23 Belgian sites collected over five sampling rounds were screened using bacterial enrichment, spot assays and double-layer agar assays. Host range was assessed against 219 *Neisseria* isolates, including 68 *N. gonorrhoeae*, 29 *N. meningitidis* and 122 commensal isolates. Phage preparations were examined by transmission electron microscopy (TEM). Oxford Nanopore reads were assembled using Plaque2Seq. Polished contigs were assessed using CheckV, classified using geNomad and annotated using Pharokka. taxMyPhage evaluated genus- and species-level assignments and sequence similarity.

**Results:** One wastewater sample (1/79; 1.3%) yielded plaques against *Neisseria subflava*. Spot assays showed clearing in 47/219 isolates (21%) across six species: *N. subflava, N. oralis, N. meningitidis, N. mucosa, N. cinerea*, and *N. elongata*. No clearing was observed in *N. gonorrhoeae*. Four *N. meningitidis* isolates showed weak clearing but did not form plaques. Viral contigs were assigned to *Caudoviricetes* and *Inoviridae*. TEM revealed capsid-like particles without definitive virion morphology.

**Conclusions:** Wastewater-derived bacteriophage preparations showed clearing activity against several commensal *Neisseria* species and *N. meningitidis*, but not *N. gonorrhoeae*. Genomic analyses revealed phage diversity, although TEM could not establish definitive virion morphology. These findings warrant further investigation of commensal *Neisseria*-associated phages and their host-range potential

## Introduction

The emergence and spread of antimicrobial resistance (AMR) in *Neisseria gonorrhoeae*, the causative agent of gonorrhoea, represent a major global public health challenge. An estimated 82.4 million new gonococcal infections occurred worldwide in 2020 (1). Untreated infections can lead to serious complications, including pelvic inflammatory disease, infertility and ectopic pregnancy, and may increase the risk of HIV acquisition (2). The control of gonorrhoea is further complicated by the ability of *N. gonorrhoeae* to acquire antimicrobial resistance through chromosomal mutations and horizontal gene transfer, including homologous recombination with closely related commensal *Neisseria* species (3–5).

Over recent decades, *N. gonorrhoeae* has developed resistance to multiple antimicrobial classes previously used for gonorrhoea treatment, including sulfonamides, penicillins, tetracyclines, macrolides and fluoroquinolones (4). Extended spectrum cephalosporins, particularly ceftriaxone, remain central to recommended treatment regimens(M Unemo et al., 2020) . However, the emergence and international spread of gonococcal strains with reduced susceptibility or resistance to ceftriaxone have raised concerns about the continued effectiveness of current treatment options (Unemo et al., 2019). These developments underscore the need to investigate alternative antimicrobial strategies against multidrug-resistant *N. gonorrhoeae*.

Bacteriophage therapy has regained interest as a potential strategy for treating infections caused by antimicrobial-resistant bacteria. Bacteriophages are viruses that infect bacteria and exhibit diverse replication strategies, including lytic, lysogenic and chronic infection cycles (7, 8) . Lytic bacteriophages, which undergo productive infection resulting in bacterial lysis, are of particular interest for therapeutic applications because of their host specificity and ability to replicate in susceptible bacterial hosts (9). Phage-based approaches have been investigated against several clinically important antimicrobial-resistant pathogens, including *Klebsiella pneumoniae, Pseudomonas aeruginosa, Acinetobacter baumannii* and *Staphylococcus aureus* (9–11). However, their potential application against *N. gonorrhoeae* remains largely unexplored.

Despite growing interest in bacteriophage therapy, relatively little is known about bacteriophages capable of infecting *Neisseria* species, particularly *N. gonorrhoeae*. Genomic studies have identified multiple prophage-associated regions in gonococcal genomes, including sequences related to double-stranded DNA (dsDNA) and filamentous single-stranded DNA (ssDNA) bacteriophages (12). Experimental studies have also reported the induction of certain gonococcal prophage elements and the production of phage-associated particles (13, 14). However, these findings do not establish the existence of naturally occurring bacteriophages capable of productive lytic infection *of N. gonorrhoeae*, which have yet to be conclusively characterized.

The limited identification of bacteriophages infecting *N. gonorrhoeae* may partly reflect its restricted ecological niche. As a human-adapted pathogen, *N. gonorrhoeae* primarily colonizes the mucosal surfaces of the urogenital tract, rectum and oropharynx. Unlike bacteria inhabiting diverse environmental reservoirs, gonococci may have fewer opportunities to encounter environmental bacteriophages. This ecological specialization could contribute to the difficulty of isolating naturally occurring bacteriophages capable of infecting *N. gonorrhoeae*, although the factors underlying their apparent scarcity remain poorly understood.

Several commensal *Neisseria* species, including *N. subflava*, *N. mucosa* and *N. cinerea*, commonly colonize the human oropharynx and form part of the resident microbiota (15). These species are phylogenetically related to *N. gonorrhoeae* and share certain cell-surface structures, including outer membrane proteins and type IV pili, that could potentially serve as bacteriophage receptors (16, 17). Commensal *Neisseria* species also exchange genetic material with pathogenic *Neisseria* through horizontal gene transfer, particularly natural transformation and homologous recombination (Kimble et al., 2026; Manoharan-Basil et al., 2021; Unemo & Shafer, 2014). Although these genetic and structural similarities do not necessarily imply shared bacteriophage susceptibility, they provide a rationale for investigating commensal *Neisseria* as potential hosts for bacteriophage discovery.

Wastewater represents a complex microbial environment containing diverse bacterial populations and their associated bacteriophages (18, 19) . Wastewater treatment systems receive microbial input from human, animal and environmental sources, providing opportunities for interactions between bacteriophages and bacterial hosts. Consequently, wastewater has been widely investigated as a source for isolating bacteriophages against clinically relevant bacterial pathogens (18) . However, the diversity and host range of wastewater-derived bacteriophages associated with *Neisseria* species remain poorly characterized. Systematic screening of wastewater using pathogenic and commensal *Neisseria* hosts may therefore provide opportunities to identify previously uncharacterized bacteriophages and investigate their interactions with members of this genus(20) .

This study aimed to isolate and characterize bacteriophages from wastewater samples collected across Belgium and assess their activity against pathogenic and commensal *Neisseria* species. Wastewater samples were screened using bacterial enrichment cultures and plaque assays, followed by purification of plaque-derived preparations and evaluation of their host range across a panel of *Neisseria* isolates. The recovered preparations were further characterized using transmission electron microscopy (TEM) and whole-genome sequencing (WGS), followed by bioinformatic analysis of assembled viral sequences. By integrating phenotypic screening, morphological observations and genomic characterization, this study sought to expand current knowledge of *Neisseria*-associated bacteriophages and provide a foundation for future investigations of their host specificity and potential for host-range adaptation towards *N. gonorrhoeae*.

## Materials and Methods

### Wastewater sample collection and processing

Wastewater samples were obtained in collaboration with Sciensano, the Belgian national public health institute, from wastewater treatment plants across Belgium. A total of 79 wastewater samples were collected from 23 sites over five sampling rounds between March and April 2025. For reporting purposes, collection sites were designated Site 1-Site 23, with consistent identifiers maintained across sampling rounds. Upon arrival at the laboratory, wastewater samples were stored at 4 °C. For enrichment, each sample was vortexed, and a 1 mL aliquot was added to 4 mL of 2× gonococcal (GC) broth (Becton, Dickinson and Company, Sparks, MD, USA) supplemented with IsoVitaleX enrichment.

### Bacterial isolates and culture conditions

Bacterial isolates used for bacteriophage isolation and subsequent host-range screening were obtained from the ITM laboratory culture collection. Isolates were recovered from stocks stored at −80 °C and subcultured on Columbia agar supplemented with 5% sheep blood. Cultures were incubated at 37°C in an atmosphere containing 5% CO₂ for 18-24 h. Freshly grown bacterial colonies were suspended in phosphate-buffered saline (PBS), and suspension turbidity was adjusted using a McFarland densitometer according to the requirements of the respective assays.

### Bacteriophage isolation from wastewater by culture enrichment method

Wastewater samples were enriched separately with two bacterial host pools. One pool comprised 10 *Neisseria gonorrhoeae* isolates (Supplementary Table 1), and the other comprised 10 commensal *Neisseria* isolates (Supplementary Table 2). Individual bacterial suspensions were prepared from freshly grown cultures and adjusted to 1.1-1.3 McFarland units. For each panel, 1,000 µL of each individual bacterial suspension was combined to prepare the corresponding host pool.

For each enrichment, 1 mL of vortexed wastewater was combined with 4 mL of 2× GC broth supplemented with BBL IsoVitaleX Enrichment (Becton, Dickinson and Company, Sparks, MD, USA) and 500 µL of the corresponding host pool. Enrichment cultures were incubated overnight at 37 °C in an atmosphere containing 5-7% CO₂ with agitation at 80 rpm.

After incubation, a 1 mL aliquot of each enrichment culture was centrifuged at 6,000 × g for 30 min to pellet bacterial cells and particulate matter. A 750 µL aliquot of the resulting supernatant was transferred to a spin-X centrifuge tube fitted with 0.22 µm filter and centrifuged at 13,000 × g for 5 min. The filtrates were stored at 2-8 °C until bacteriophage screening.

### Bacteriophage detection and isolation

Bacteriophage activity in the enrichment filtrates was screened by spot assays on bacterial lawns prepared using the double-layer agar (DAL) method. To prepare each lawn, 180 µL of bacterial suspension adjusted to 1.1-1.3 McFarland units was mixed with 5 mL of semisolid gonococcal (GC) medium containing 0.6% (w/v) agar and supplemented with 0.2% maltose and 10% IsoVitaleX. The mixture was poured over a GC agar base plate.

A 10 µL aliquot of each enrichment filtrate was spotted onto the corresponding bacterial lawn. Plates were incubated for 4 days at 37 °C in an atmosphere containing 5-7% CO₂ and examined every 24 h for visible zones of clearing. Filtrates that produced clearing were subsequently tested for plaque formation using the DAL plaque assay (21). Three individual plaques were picked from lawns of *Neisseria subflava* 811/2 and propagated separately to establish preparations 4.1, 4.2, and 5.5.

### Bacteriophage purification, propagation and titration

Preparations 4.1, 4.2, and 5.5 each underwent ten successive rounds of streaking using the dilution-streaking double-agar-layer (DS-DAL) method (22). In each round, phage-containing material was streaked on GC agar before a semisolid agar (0.6% (w/v)) overlay containing *N. subflava* 811/2 was applied. Individual plaques that developed along the streaks were picked for further propagation. Two plaque-derived preparations were retained from each parent (4.1.1 and 4.1.2 from 4.1, 4.2.1 and 4.2.2 from 4.2, and 5.5.1 and 5.5.2 from 5.5).

Phage-containing material was recovered from the agar overlay in saline-magnesium (SM) buffer. The recovered agar was disrupted and centrifuged at 6,000 × g for 30 min at 4 °C to remove agar and bacterial debris. Each phage preparations was serially diluted tenfold to 10⁻⁷ and dilutions from 10⁻² to 10⁻⁷ were plated, and titers were calculated from plaque counts and expressed as plaque-forming units per millilitre (PFU/mL). All six clarified preparations were used for transmission electron microscopy (TEM), DNA isolation and sequencing.

### Host range analysis

The three initial preparations (4.1, 4.2, and 5.5) were tested by spot assay against 219 *Neisseria* isolates, comprising 68 *N. gonorrhoeae*, 29 *N. meningitidis*, and 122 isolates representing 10 additional *Neisseria* species (Supplementary Table 3). Bacterial lawns were prepared using the DAL method, and aliquots of each preparation were spotted onto the agar surface. Phosphate-buffered saline (PBS) was spotted onto the bacterial lawns in place of the phage preparation as a negative control. After incubation, clearing at the spotted sites was assessed visually and scored as absent (−), weak (+), moderate (++), or strong (+++).

### Transmission electron microscopy

Transmission electron microscopy (TEM) was performed at Sciensano (Brussels, Belgium) to examine the morphology of particles representing six plaque-derived preparations (4.1.1, 4.1.2, 4.2.1, 4.2.2, 5.5.1 and 5.5.2). Specimens were prepared as described by Mast and Demeestere (23). Briefly, electron microscopy grids were pretreated with Alcian blue to increase hydrophilicity. Specimens were prepared using the drop-on-grid deposition method, washed twice with distilled water and negatively stained with 2% uranyl acetate.

Grids were examined using a Tecnai Spirit transmission electron microscope operating at 120 kV. Digital micrographs were acquired using a bottom-mounted 4K x 4K Eagle CCD camera at a nominal magnification of 30,000x. Particle morphology and size were assessed from calibrated electron micrographs.

### DNA extraction, Nanopore sequencing and bioinformatic analysis

DNA was extracted from six plaque-derived bacteriophage preparations (4.1.1, 4.1.2, 4.2.1, 4.2.2, 5.5.1, and 5.5.2) using the PureLink Viral RNA/DNA Mini Kit (Invitrogen, Thermo Fisher Scientific) according to the manufacturer’s instructions. Sequencing libraries were prepared from the extracted DNA and sequenced on a MinION (Oxford Nanopore Technologies).

Genome assembly was performed using the Plaque2Seq workflow(24). Briefly, Oxford Nanopore reads were split into 300-bp fragments, normalised to a target coverage of 150× using BBNorm (https://github.com/BioInfoTools/BBMap/blob/master/sh/ bbnorm.sh), and assembled *de novo* with SPAdes (25). Candidate viral contigs were selected following initial assessment with CheckV (26).

Terminal overlaps were screened and trimmed where detected. Reads were mapped back to the candidate contigs for polishing with Pilon, and the polished contigs were reassessed with CheckV to estimate completeness and host-derived contamination. In a separate analysis, sequencing reads were mapped to the *Neisseria subflava* ATCC 49275 chromosome (GenBank accession CP039887.1), which served as a surrogate reference for the isolation host, *N. subflava* 811/2. The proportion of reads mapping to the reference was calculated for each preparation.

Polished contigs were subsequently analysed using geNomad (27) for viral sequence identification and taxonomic classifciation. Genus- and species-level assignments of double-stranded DNA phage candidates were further evaluated using taxMyPhage (28). The taxMyPhage similarity module was used to calculate pairwise intergenomic nucleotide similarity among all 22 polished contigs and visualise the results as an upper-triangular heatmap. Polished contigs were also compared with reference bacteriophage genomes using BLASTN. Coding sequences were predicted and functionally annotated using Pharokka (29). Genomic organization and amino acid sequence identity between homologous coding sequences were visualized using Clinker (30).

The raw reads are deposited under the following accession: PRJNA1566557.

## Results

### Wastewater screening and initial bacteriophage isolation

A total of 79 wastewater samples collected from 23 sites across Belgium over five sampling rounds were screened for bacteriophage activity against *N. gonorrhoeae* and other *Neisseria* species. No clearing against *N. gonorrhoeae* was observed in the initial screening assays. In contrast, one wastewater sample (1/79; 1.3%), collected from Site 21, showed spot-assay result clearing against *N. subflava* isolate 811/2 (Supplementary Figure 1). Subsequent examination using the double-layer agar method confirmed plaque formation on the *N. subflava* (Supplementary Figure 2). Plaque-derived material was selected for further purification and characterization.

### Plaque isolation and purification

The positive wastewater-derived preparation produced distinct plaques on *N. subflava* isolate 811/2 in the double-layer agar assay (Supplementary Figure 2). Three morphologically distinct plaques were selected for successive rounds of purification, yielding lineages 4.1, 4.2 and 5.5 (Supplementary Figure 3). Phage preparations were recovered in SM buffer and used for host-range testing. Two purified plaques from each of the three lineages (4.1.1, 4.1.2, 4.2.1, 4.2.2, 5.5.1 and 5.5.2) were selected for transmission electron microscopy (TEM) and whole-genome sequencing (WGS).

### Host range activity against *Neisseria* species

The three phage preparations (4.1, 4.2, and 5.5) were tested by spot assay against 219 *Neisseria* isolates (Supplementary Table 3). Clearing was scored as absent (−), weak (+), moderate (++), or strong (+++). Each isolate received the same score with all three preparations.

Overall, 47 of 219 isolates (21%) showed weak to strong clearing. These included 33/74 *N. subflava*, 4/11 *N. oralis*, 4/29 *N. meningitidis*, 3/19 *N. mucosa*, 2/6 *N. cinerea*, and 1/4 *N. elongata*. Among the 33 *N. subflava* isolates that showed clearing, six showed weak, ten moderate, and 17 strong clearing. The four *N. meningitidis* isolates with weak clearing did not form plaques in the double-layer agar assay. None of the 68 *N. gonorrhoeae* isolates showed clearing.

### Morphological characterization of plaque-derived phage preparations

Six negatively stained phage eluates, two from each of three plaque lineages (4.1, 4.2, and 5.5), were examined by transmission electron microscopy (TEM). The titres were 4.4 × 10⁷ and 2.1 × 10⁷ PFU/mL for 4.1.1 and 4.1.2, 2.8 × 10⁷ and 1.3 × 10⁷ PFU/mL for 4.2.1 and 4.2.2, and 5.0 × 10⁶ and 8.0 × 10⁶ PFU/mL for 5.5.1 and 5.5.2, respectively (Supplementary Figure 4).

All six preparations contained abundant, approximately spherical capsid-like particles with apparent concentric layers (Supplementary Figure 5). Particle morphology appeared similar across preparations. The capsid-like particles fell into two approximate diameter ranges (25-35 nm and 35-60 nm). Larger irregular structures (approximately 55-85 nm), bacterial cell-wall fragments, and other particulate material were also observed (Supplementary Figure 5). No distinct tails were visible, and intact virions could not be reliably identified among the capsid-like particles. The TEM observations therefore did not permit definitive morphology-based classification.

### Genomic characterization of bacteriophage preparations

Across the six preparations, 27,397 of 427,902 sequencing reads (6.40%) mapped to the *Neisseria subflava* ATCC 49275 chromosome (CP039887.1), which served as a surrogate reference for the isolation host, *N. subflava* 811/2. The proportion of reads mapping to the reference ranged from 2.06% to 10.92% across preparations (Supplementary Table 4).

Plaque2Seq yielded 22 polished contigs, all classified as viral by geNomad. Four contigs assigned to *Caudoviricetes* were recovered from preparations 4.1.1, 4.1.2, 4.2.1, and 5.5.1 and ranged from 38,171 to 39,523 bp. CheckV classified these contigs as medium quality before polishing and high quality afterward, with post-polishing completeness estimates of 100%. The 18 contigs assigned to *Inoviridae* ranged from 4,424 to 7,060 bp and clustered into five sequence groups. After polishing, all 18 were classified as medium quality, with completeness estimates of 55.70-89.08%. Two *Inoviridae* contigs, one from preparation 4.1.2 and one from 4.2.1, were classified by CheckV as complete before polishing based on direct terminal repeats. After polishing, CheckV classified both as medium quality, with completeness estimates of 89.06% and 89.08%, respectively. CheckV estimated 0% contamination for all 22 polished contigs (Supplementary Table 4).

The pairwise sequence similarity heatmap showed one block comprising the four Caudoviricetes contigs (98.3-99.5% similarity) and five blocks among the 18 Inoviridae contigs. One Inoviridae block comprised six 5,851-bp contigs, one from each preparation, with pairwise similarity scores of 100.0% (Figure 1).

**Figure 1:**
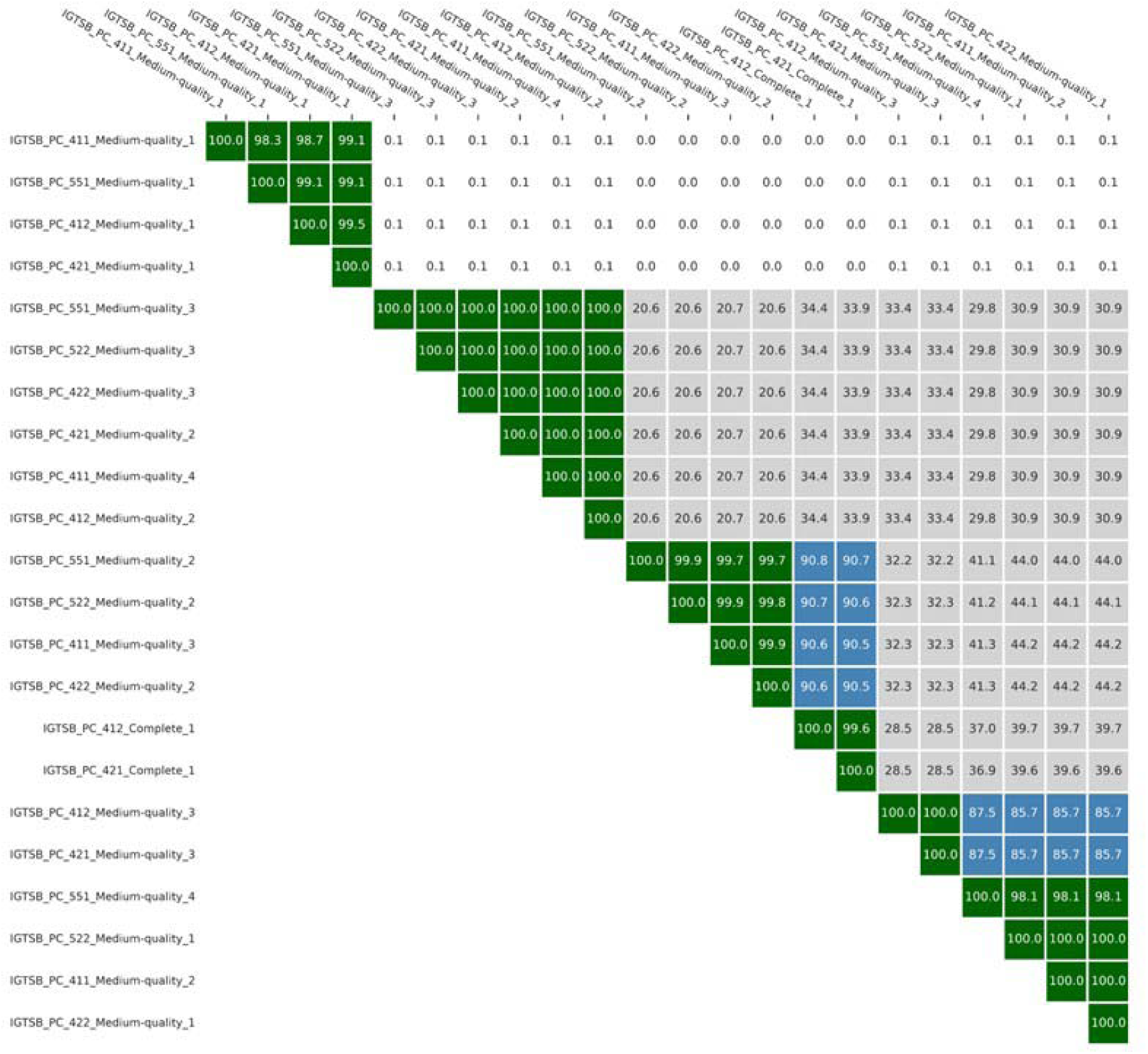
Pairwise sequence similarity among the 22 polished Plaque2Seq contigs. Rows and columns represent individual contigs. Cells show pairwise similarity scores as percentages, and the diagonal shows self-comparisons.

BLASTN searches against the bacteriophage reference database identified local matches for all four *Caudoviricetes* contigs. For each contig, the highest-scoring alignment was to Burkholderia phage BcepMu (GenBank accession AY539836), with 67.68–67.75% nucleotide identity across 1,575 bp. Across all alignments to BcepMu, total query coverage was 6% for each contig (Supplementary Table 5). None of the 18 *Inoviridae* contigs yielded a BLASTN hit in this database. TaxMyPhage returned no qualifying matches under default settings, leaving genus- and species-level assignments unresolved.

### Functional annotation and genome organization

Pharokka predicted 440 coding sequences (CDSs) across the 22 polished contigs, including 254 on the four *Caudoviricetes* contigs and 186 on the 18 *Inoviridae* contigs (Supplementary Table 6). Clinker comparisons of representative *Caudoviricetes* contigs showed broadly conserved synteny. Shared predicted proteins included a terminase small subunit, an endolysin, a major head protein, a tail tape measure protein, and a baseplate spike protein (Figure 2a).

**Figure 2:**
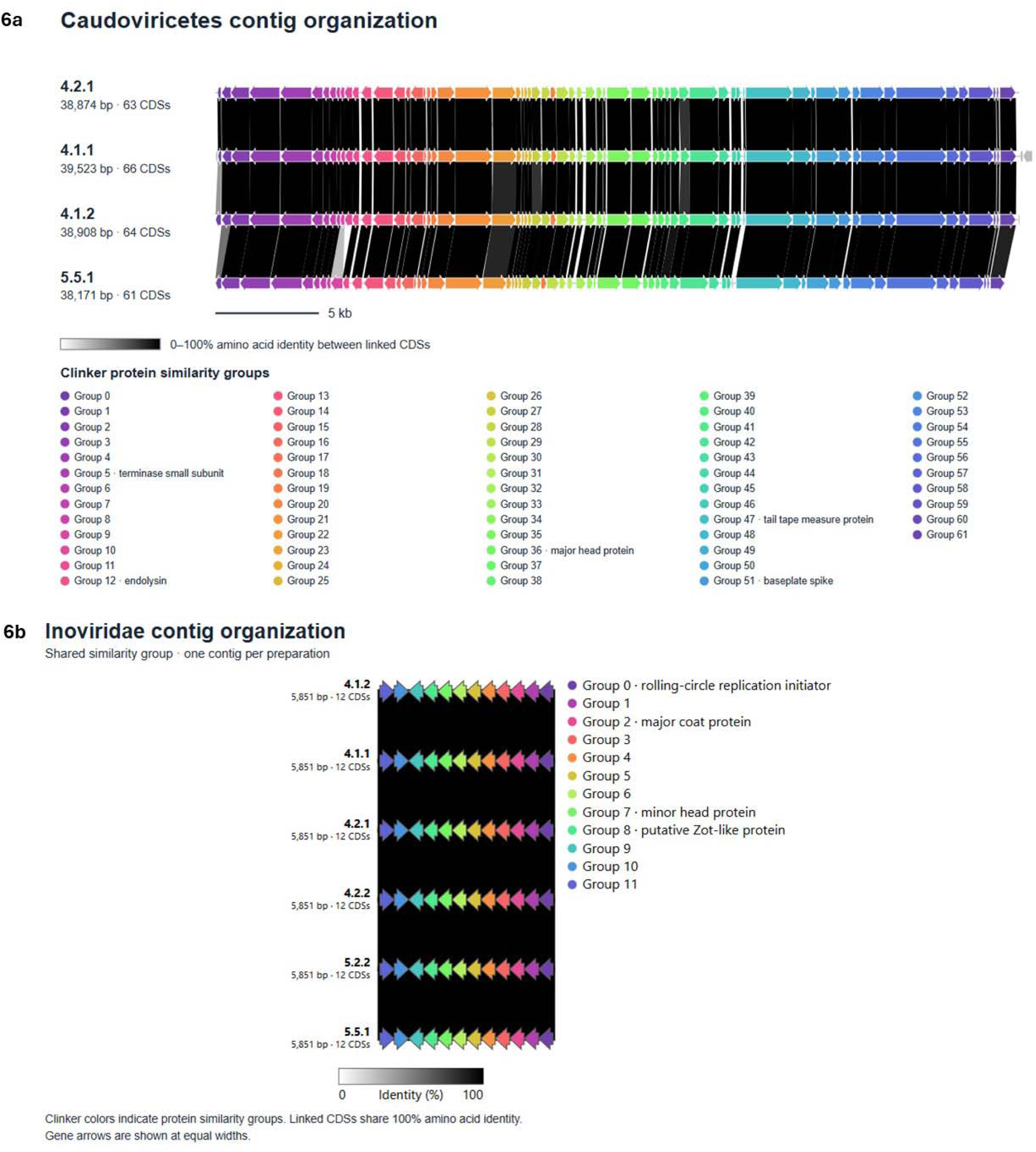
Synteny of polished Caudoviricetes and Inoviridae contigs. (a) Comparison of the four Caudoviricetes contigs recovered from preparations 4.2.1, 4.1.1, 4.1.2, and 5.5.1. (b) Comparison of six 5,851-bp Inoviridae contigs from a single sequence group, one per preparation. Arrows indicate coding sequence orientation, colours denote Clinker protein similarity groups, and link shading indicates amino acid identity. In panel **b**, linked proteins share 100% amino acid identity and arrows are displayed at equal widths.

The representative *Inoviridae* contigs belonged to a single sequence group, with one 5,851-bp contig from each of the six preparations. All 12 CDSs occurred in the same order and orientation, and corresponding proteins shared 100% amino acid identity. Shared annotations included a rolling-circle replication initiator, a major coat protein, and a putative Zot-like protein (Figure 2b).

Pharokka assigned eight CDSs on *Caudoviricetes* contigs and ten on *Inoviridae* contigs to the integration and excision category (Supplementary Table 6). The lifestyles of the plaque-forming phages and the association of individual contigs with infectious particles remain unresolved.

### Integration of phenotypic, genomic and TEM findings

The wastewater-derived preparations formed discrete plaques on *N. subflava* 811/2. In spot assays, the three preparations produced clearing in 47 of 219 isolates (21%) across six *Neisseria* species. The four *N. meningitidis* isolates with weak spot clearing did not form plaques in double-layer agar, and none of the 68 *N. gonorrhoeae* isolates showed clearing.

Plaque2Seq yielded 22 polished viral contigs across the six sequenced preparations, including four assigned to *Caudoviricetes* and 18 to *Inoviridae*. Clinker comparisons showed conserved synteny among the representative contigs displayed for both groups. The *Caudoviricetes* contigs shared predicted genes involved in head assembly, DNA packaging, tail structure, and lysis. Within one *Inoviridae* sequence group, six representative contigs, one from each preparation, shared the same order and orientation of all 12 coding sequences, and corresponding proteins had 100% amino acid identity (Figure 2 a,b).

TEM revealed abundant capsid-like particles, with insufficient morphological detail to identify intact virions or classify them definitively (Supplementary Figure 5). Together, these findings establish plaque-forming activity on *N. subflava* 811/2 and document two groups of phage-associated sequences in the preparations. Which contigs correspond to the phages responsible for plaque formation remains unresolved.

## Discussion

One of 79 wastewater samples (1.3%) yielded plaque-forming activity on *N. subflava* 811/2. Two plaque-derived preparations from each of three lineages were selected for sequencing and transmission electron microscopy (TEM). The low recovery frequency is consistent with the difficulty of isolating propagable phages against *Neisseria*. Laumen et al. (2022) recovered no propagable phages against *N. gonorrhoeae* from 210 oropharyngeal and anorectal swabs, while genomic surveys have documented diverse phage-associated sequences within the genus (31) . Differences in sample source, target species, and assay conditions limit direct comparison. The recovery frequency in our study describes plaque formation on strain 811/2 under the conditions tested.

The three preparations used for host-range screening produced identical spot-assay scores for each isolate. Clearing was observed in 47 of 219 isolates (21%) across six *Neisseria* species. All four *N. meningitidis* isolates with weak clearing failed to form plaques in double-layer agar, and none of the 68 *N. gonorrhoeae* isolates showed clearing. The *N. meningitidis* findings illustrate the distinction between spot clearing and productive infection. Spot clearing can arise through mechanisms such as lysis from without (32). The mechanism underlying the observed clearing remains unknown.

Plaque2Seq recovered 22 polished viral contigs across the six preparations, including four assigned to *Caudoviricetes* and 18 to *Inoviridae*. Clinker comparisons showed broadly conserved synteny among representative *Caudoviricetes* contigs, including regions encoding predicted head, DNA-packaging, and tail proteins (Figure 2a). Synteny was also conserved within a shared *Inoviridae* sequence group. Six representative contigs, one from each preparation, had the same order and orientation of all 12 coding sequences, and corresponding proteins shared 100% amino acid identity (Figure 2b). TaxMyPhage returned no qualifying matches under default settings, suggesting that the *Caudoviricetes* contigs may represent previously uncharacterized phages. The highest-scoring BLASTN alignments for the four *Caudoviricetes* contigs were to *Burkholderia* phage BcepMu, with just 6% total query coverage per contig. Genus- and species-level assignments therefore remained unresolved.

Inoviruses are filamentous single-stranded DNA phages that typically establish chronic infections and release progeny by extrusion without lysing the host cell. Some integrate into the bacterial chromosome, and some can produce plaques by slowing bacterial growth (33). The predicted rolling-circle replication initiator and major coat protein in the shared *Inoviridae* group were consistent with an inovirus-like genome organization. Pharokka also assigned coding sequences in both viral groups to the integration and excision category. These annotations suggest potential integration-related functions, whose activity remains unverified. Whether the *Inoviridae* sequences represent phages capable of chronic particle release or contribute to plaque formation on strain 811/2 remains unknown.

TEM showed abundant capsid-like particles in heterogeneous preparations. Distinct tails and filamentous virions were not resolved, leaving the observed particles unassigned to either genomic group. Plaque-forming titres quantified infective activity on strain 811/2. The particles and assembled sequences responsible for that activity remain unidentified.

Several limitations warrant consideration. Host-range assessment relied primarily on spot assays, leaving the productive host range unresolved. CheckV completeness estimates varied across the polished contigs, and functional assignments relied on sequence annotation. Across the six sequencing libraries, 6.40% of reads aligned to the surrogate *N. subflava* chromosome. CheckV estimated 0% host-derived contamination in the 22 polished viral contigs. TEM did not resolve intact virion morphology or link observed particles to viral sequences. Finally, recovery from a single positive wastewater sample limits conclusions about environmental prevalence and distribution.

The observed plaque formation establishes infective activity on *N. subflava* 811/2. A priority for future work is to establish which viral genomes correspond to reproducible plaque formation on this isolate. Quantitative plaque assays and efficiency-of-plating measurements could clarify whether spot clearing in other isolates reflects productive infection (34) . Linking individual genomes to the plaque-forming agents would also help determine which predicted structural and integration-related functions are associated with the observed activity.

## Conclusions

Wastewater-derived preparations formed plaques on *Neisseria subflava* 811/2 and produced spot clearing across six *Neisseria* species. The four *N. meningitidis* isolates that showed weak spot clearing did not form plaques in double-layer agar, and none of the tested *N. gonorrhoeae* isolates showed clearing. Genome assembly recovered contigs assigned to *Caudoviricetes* and *Inoviridae*, and TEM revealed capsid-like particles. Which viral sequences and particles correspond to the phages responsible for plaque formation on *N. subflava* 811/2 remains unresolved.

## Acknowledgments

Wastewater samples were obtained from the National wastewater surveillance coordinated by Sciensano and funded by the regional and federal Belgian health authorities.

## Author contributions

SA, SSM-B and CK conceived the study. SA, NEM contributed to bacteriophage isolation and other laboratory experiments. BV and KVH provided wastewater samples. FB and JM contributed to the transmission electron microscopy. AKB performed DNA extraction, Oxford Nanopore sequencing and *de novo* genome assembly, under the supervision of BBX and JR. SSM-B performed the downstream bioinformatic analyses and genomic characterization. MM provided bacteriophage expertise and methodological guidance. SSM-B drafted the manuscript. All authors critically revised the manuscript and approved of the final version.

---

**Supplementary Figure 1.**
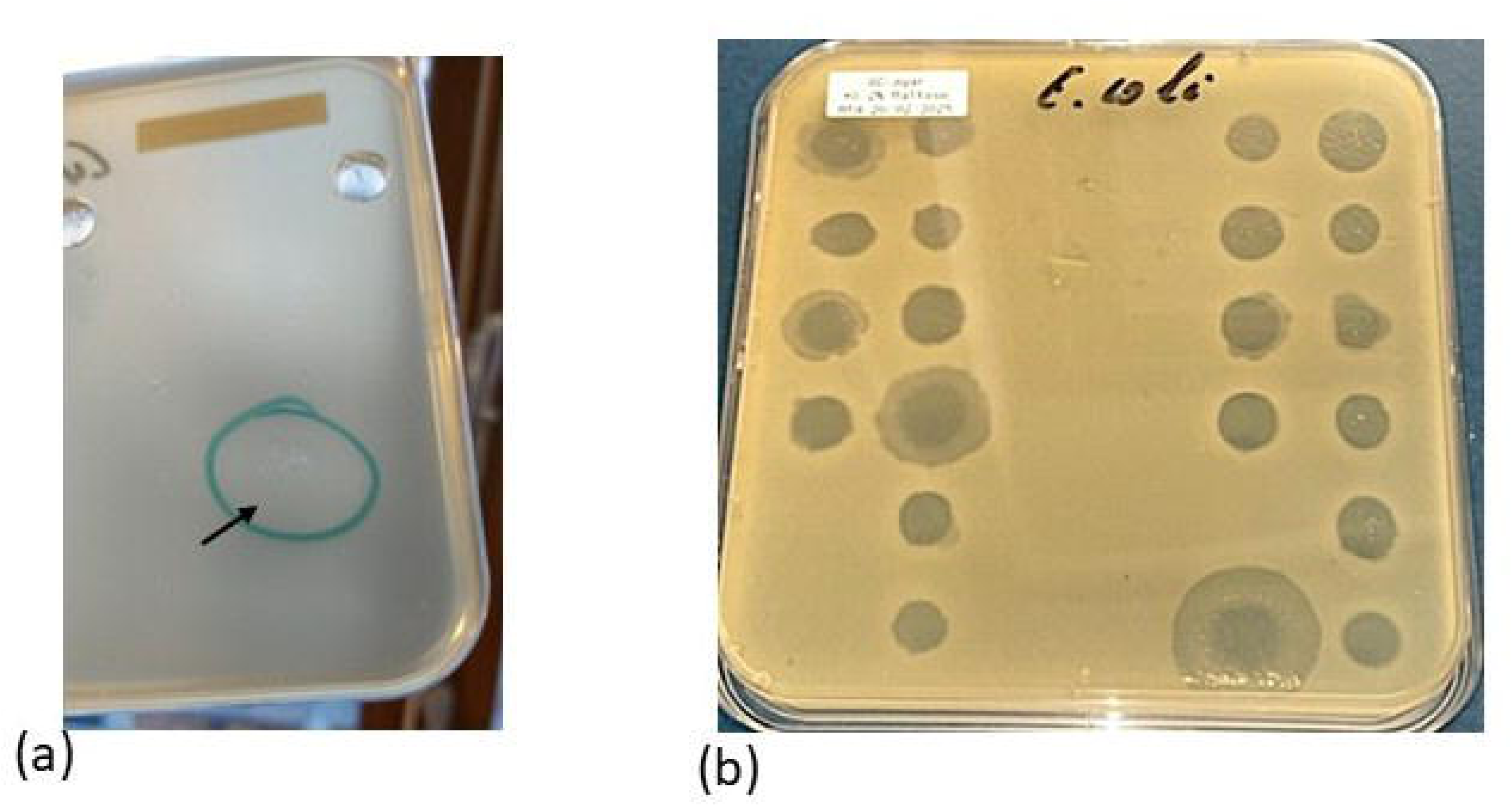
Initial detection of bacteriophage activity in wastewater Representative spot-assay results obtained following enrichment of wastewater samples with (a) *Neisseria subflava* 811/2, and (b) *Escherichia coli* (positive control). Localized bacterial clearing (black arrow) was observed with the wastewater sample collected from Site 21 against *N. subflava* 811/2. The *E. coli* positive control demonstrated the ability of the screening procedure to detect bacteriophage-associated activity.

**Supplementary Figure 2.**
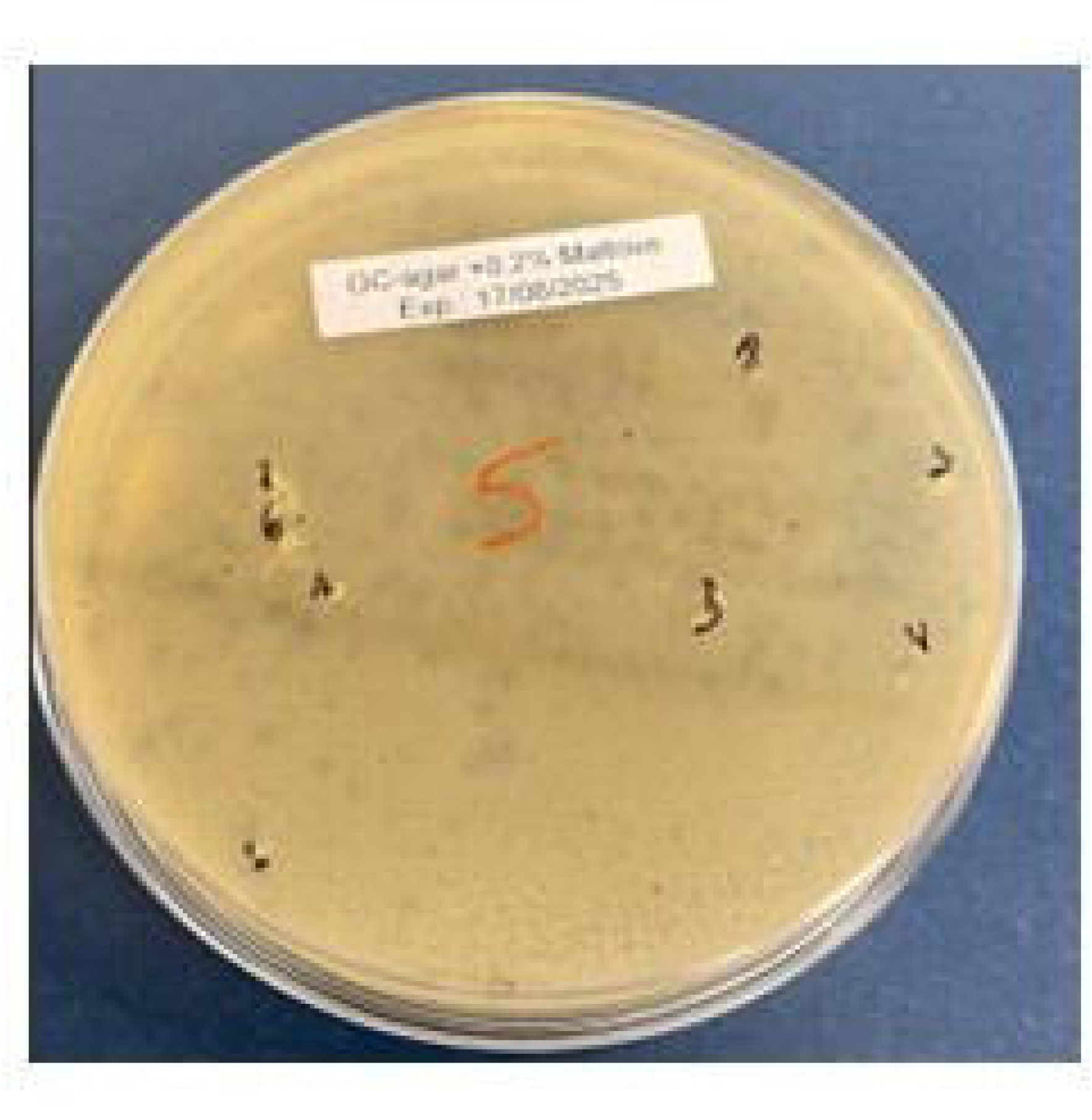
Confirmation of plaque formation using the double-layer agar assay Representative double-layer agar plate showing plaque formation by the wastewater-derived bacteriophage preparation on a lawn of *N. subflava* 811/2. The formation of discrete plaques provided further evidence of bacteriophage-associated infective activity and enabled the selection of plaque-derived material for subsequent purification.

**Supplementary Figure 3.**
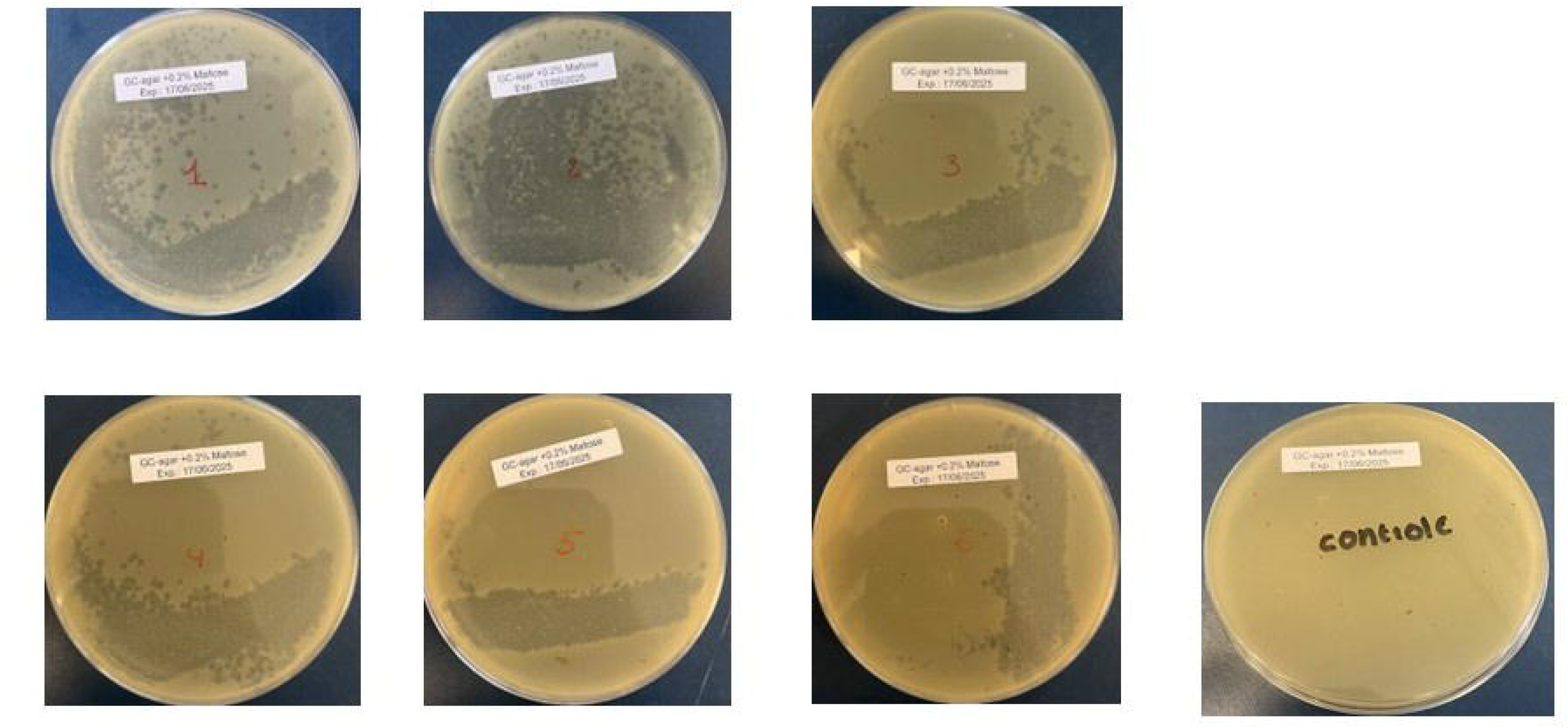
First subculture of plaque-derived bacteriophage preparations. Representative double-layer agar plates showing plaque formation following the first subculture of six selected plaque-derived preparations on *N. subflava 811/2.* Areas of confluent clearing and discrete, approximately circular plaques were observed following subculturing and dilution. A control plate containing *N. subflava* 811/2 without added phage preparation was included to assess bacterial lawn growth.

**Supplementary Figure 4.**
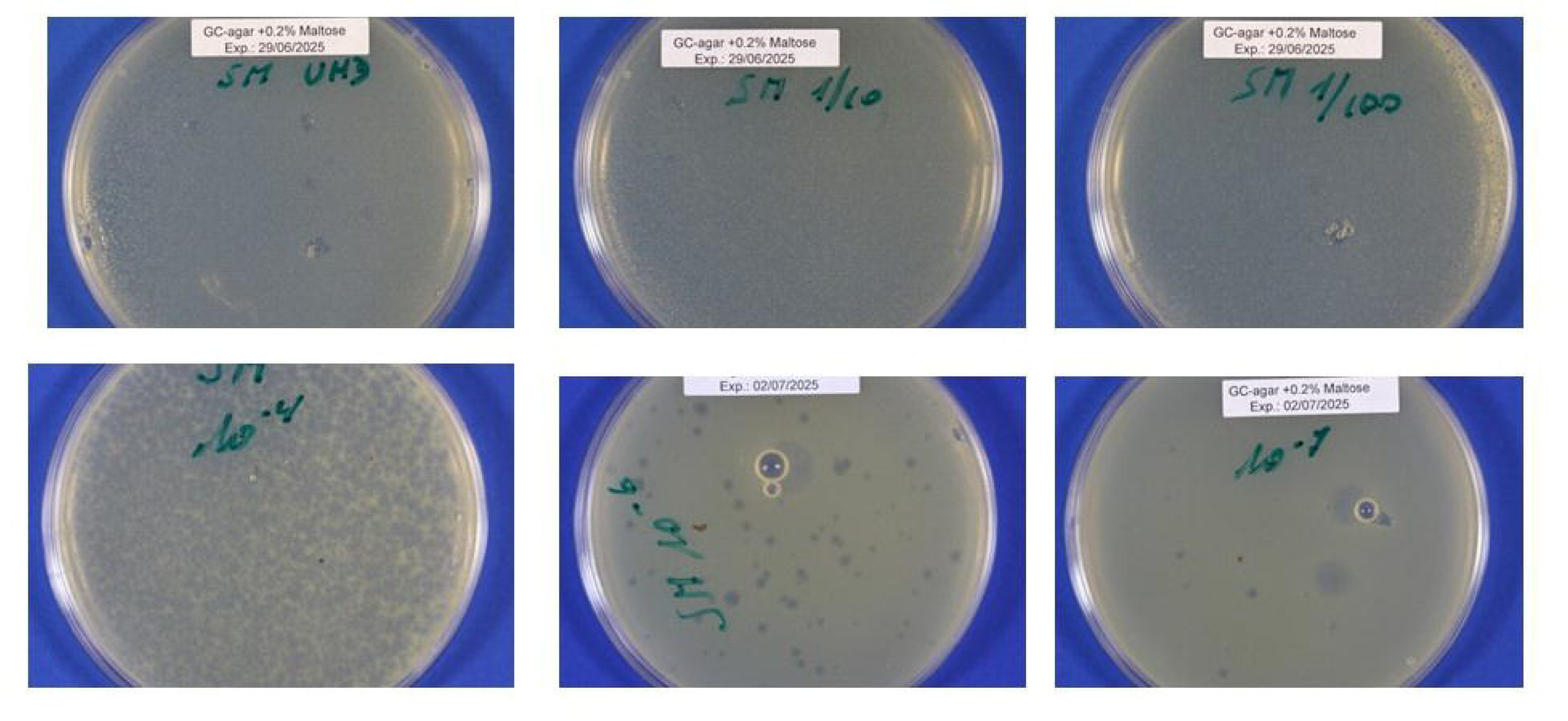
Representative plaque assays of diluted plaque-derived material. Double-layer agar plates showing representative dilutions of plaque-derived material tested on *Neisseria subflava* 811/2. The images illustrate differences in plaque density and the extent of bacterial clearing across the dilutions presented. The 10^−3^ and 10^−5^ dilutions were tested but are not shown.

**Supplementary Figure 5:**
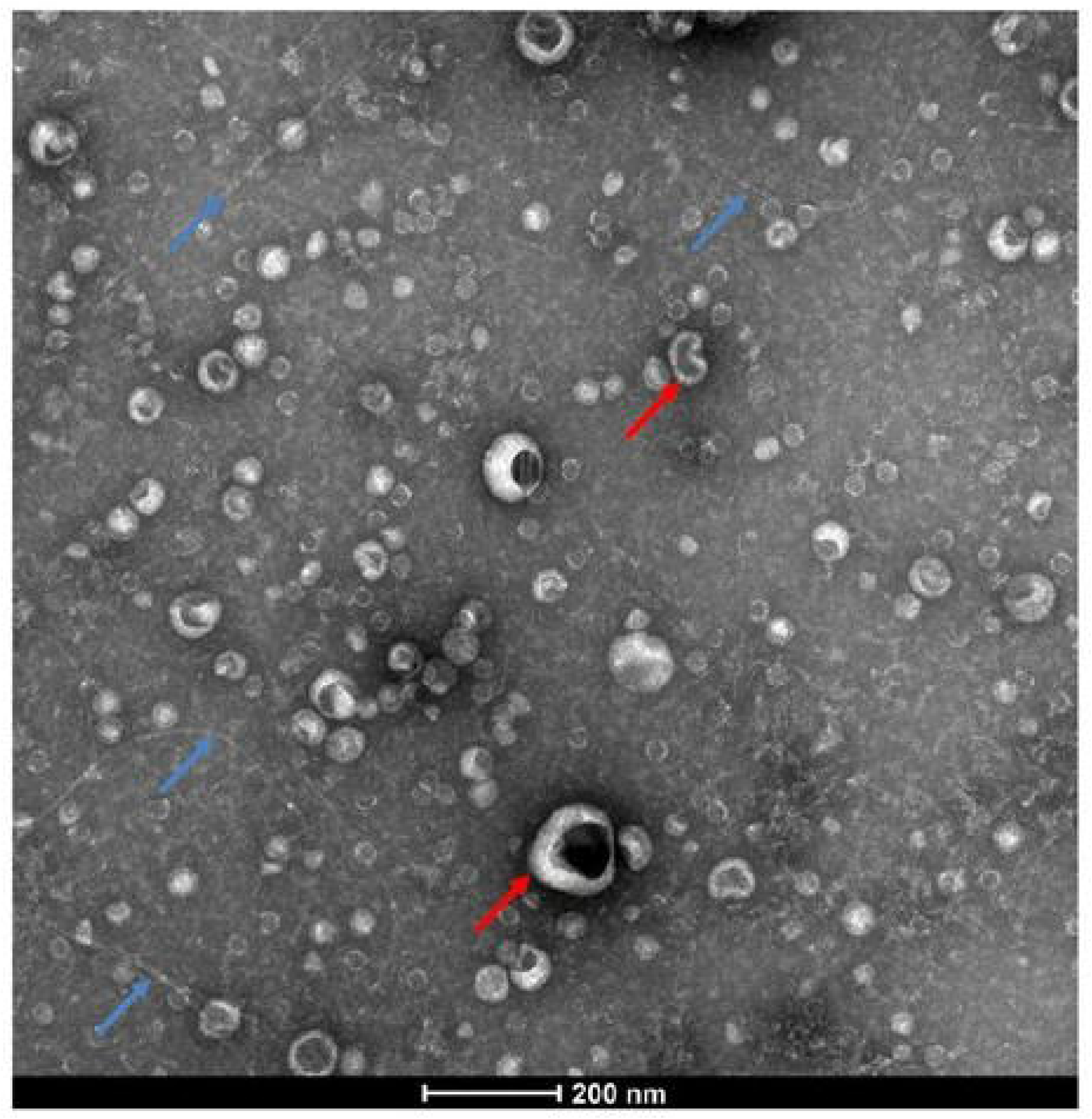
Representative transmission electron micrograph at a magnification of 30000 times illustrating the presence of (parts of) nucleocapsids of bacteriophages, and also bacterial cell wall (red arrow) and flagella (blue arrows).

